# Alexithymia mediates the altered neural processing of autobiographical guilt memories associated with social difficulties in autism

**DOI:** 10.64898/2026.11.30.770125

**Authors:** Marcos Ibáñez Montolio, Ivan González-García, Michal Rafal Zareba, Maya Visser

## Abstract

**Aims:** Autism spectrum disorders (ASD) and alexithymia have long been associated with alterations in cognitive domains underlying socio-emotional processing. However, little is known about the differences in how these independent constructs manifest themselves in the brain during processing of highly emotional information.

**Methods:** To fill this gap, 75 healthy young adults underwent a fMRI-based task eliciting self-blaming emotions through the recall of autobiographical guilt memories.

**Results:** Autistic traits were linked to increased vividness of guilt memories relived inside the scanner, and reduced task-related activity and functional connectivity. Specifically, we observed both diminished integration of anterior temporal areas with somatosensory and frontal regions involved in mentalization, interpersonal communication and embodiment of emotions; and reduced connectivity of dopaminergic midbrain with hippocampus and posterior cingulate cortex. On the other hand, alexithymia was associated with altered emotional evaluation of neutral memories, and reduced connectivity between the temporal pole and precuneus. Additionally, alexithymia mediated the neuroimaging findings associated with diminished social skills in ASD.

**Conclusion:** Our findings suggest that autism traits modulate guilt-processing within socio-conceptual and monoaminergic neuromodulatory brain networks. Notably, alexithymia’s mediation of the social skills-associated findings highlights the need to account for alexithymia-related effects when examining social difficulties in ASD.

## 1. Introduction

Autism spectrum disorders (ASD) are a group of neurodevelopmental conditions characterised by deficits in social communication, and the presence of restricted interests and repetitive behaviours (American Psychiatry Association [APA], 2022). Individuals with ASD may see their quality of life further diminish due to its high comorbidity with other neurodevelopmental and psychiatric disorders (Leitch et al., 2019; Hossain et al., 2020; Rong et al., 2021). However, recent literature suggests that the socio-emotional processing difficulties observed in ASD may partially stem from alexithymia (Cuve et al., 2022; Kinnaird et al., 2019), an often co-occurring but independent phenomenon (Bernhardt et al., 2014; Kinnaird et al., 2019) marked by difficulties identifying (DIF) and describing (DDF) feelings, and a strong inclination towards externally-oriented thinking (EOT) (Bagby et al., 1994; Jakobson et al., 2024). Alexithymia may lead to affective imbalance due to reduced emotional awareness (Taylor et al., 1989), blocking the emotion regulation process as a direct consequence of not being able to access the adaptive informational meaning of emotions (Taylor et al., 2016).

The misattribution between ASD and alexithymia-related symptoms may stem from shared deficits in multiple cognitive processes, including perspective-taking and empathic concern (Alkan Härtwig et al., 2020; Davidson et al., 2017; Moriguchi et al., 2007), which are involved in the orchestration of complex social feelings, such as guilt (Martinez et al., 2014). Despite this overlap, and supporting the separability accounts, neuroanatomical evidence suggests that ASD and alexithymia are indeed associated with alterations in distinct areas of the socio-emotional brain circuitry (Bernhardt et al., 2014; Eslinger et al., 2021). Nevertheless, relatively little is known about the differences in how alexithymia and autism traits manifest themselves in the brain during processing of highly emotional social information.

To fill this gap, we investigated whether alexithymia and autism traits are associated with differences in the neural processing of social feelings, as elicited with the recall of autobiographical guilt memories in a fMRI setting. One region that may be potentially involved in mediating these effects is the superior anterior temporal lobe (sATL). Believed to store the semantic knowledge in the brain (Binney & Ramsey, 2020), the sATL is crucial for interpreting social interactions (Olson et al., 2013) and understanding moral feelings (Zahn et al., 2007). Simultaneously, most established theories posit the monoaminergic serotonin, dopamine and noradrenaline systems as key elements enabling socially-driven emotions and cognitions (Avery & Krichmar, 2017; Eslinger et al., 2021). Accordingly, both alexithymia and autism traits have been associated with alterations in the neuromodulatory brainstem networks during rest (Montolio et al., 2026; Noppari et al., 2026).

We hypothesised that alexithymia and autism traits represent distinct constructs, associated with predominantly independent neural activity and connectivity patterns. Nonetheless, we assumed the possibility of potential overlap within the affective brain networks given the shared difficulties in related cognitive domains (Alkan Härtwig et al., 2020; Davidson et al., 2017; Moriguchi et al., 2007). Consequently, we also expected to observe alterations in the subjective characteristics of the memories associated with both phenomena.

## 2. Materials and methods

The current study follows the ethical standards of the Declaration of Helsinki and was approved by the local ethics committee (CEISH/07/2022). The guilt processing fMRI task data was originally collected as a part of a larger project on socio-affective processing differences in subclinical anxiety (Zareba et al., 2026). Data on alexithymia and autism traits was obtained as secondary measures, and were not included in the original study. Participants provided informed consent prior to participation and were monetarily remunerated at a rate of 10 euros per hour.

### 2.1 Demographic data

Alexithymia and its various facets were assessed using the Spanish version of the Toronto Alexithymia Scale (TAS-20; Bagby et al., 1994; Martínez Sánchez, 1996). This tool consists of 20 items scored on a 1 to 5 Likert scale (strongly disagree - strongly agree) divided into DIF, DDF and EOT subscales, with the possibility of obtaining an overall score by adding each subscale score. Additionally, the Spanish version of the Autism-Spectrum Quotient Short Form Questionnaire for Adults (AQ-Short; Hoekstra et al., 2011; Lugo-Marín et al., 2019), consisting of 28 items scored on a 1 to 4 Likert scale (definitely agree - definitely disagree) was employed to assess the presence of autism traits. This questionnaire comprises two higher-order factors: fascination with numbers/patterns (5 items), and social behavioural difficulties (23 items), obtained by combining the social skills (7 items), routines (4 items), switching (4 items), and imagination (8 items) subscales. An overall score can be obtained by adding all subscale scores.

### 2.2 Guilt recollection fMRI task

#### 2.2.1 Participants

The guilt recollection task in the functional magnetic resonance imaging (fMRI) was performed by a total of 84 participants, recruited in their majority from the Jaume I University community via local announcements and casual word of mouth diffusion. The typical inclusion criteria for MRI studies were applied, selecting for right-handedness as assessed by the Edinburgh Handedness Inventory (Oldfield, 1971), normal or corrected to normal vision, no history of neurological and psychiatric disorders, and not taking any psychotropic medication. Data for 3 subjects was discarded due to anomalies detected in the fMRI output. A further 6 individuals were excluded from the analysis due to incomplete demographic data (4 females, 2 males), while another 2 females were excluded from the alexithymia analysis due to lack of their TAS-20 scores. A demographic and behavioural summary of the sample is provided in ***Table 1***.

**Table 1.**
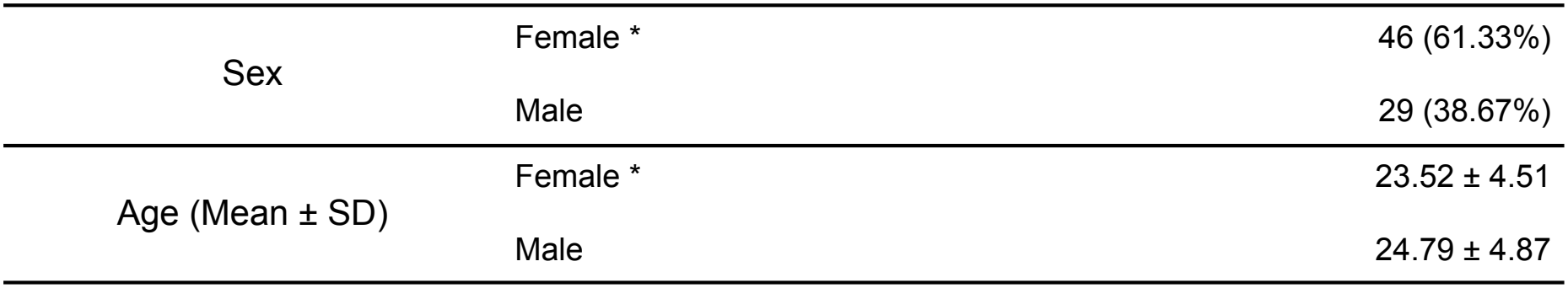
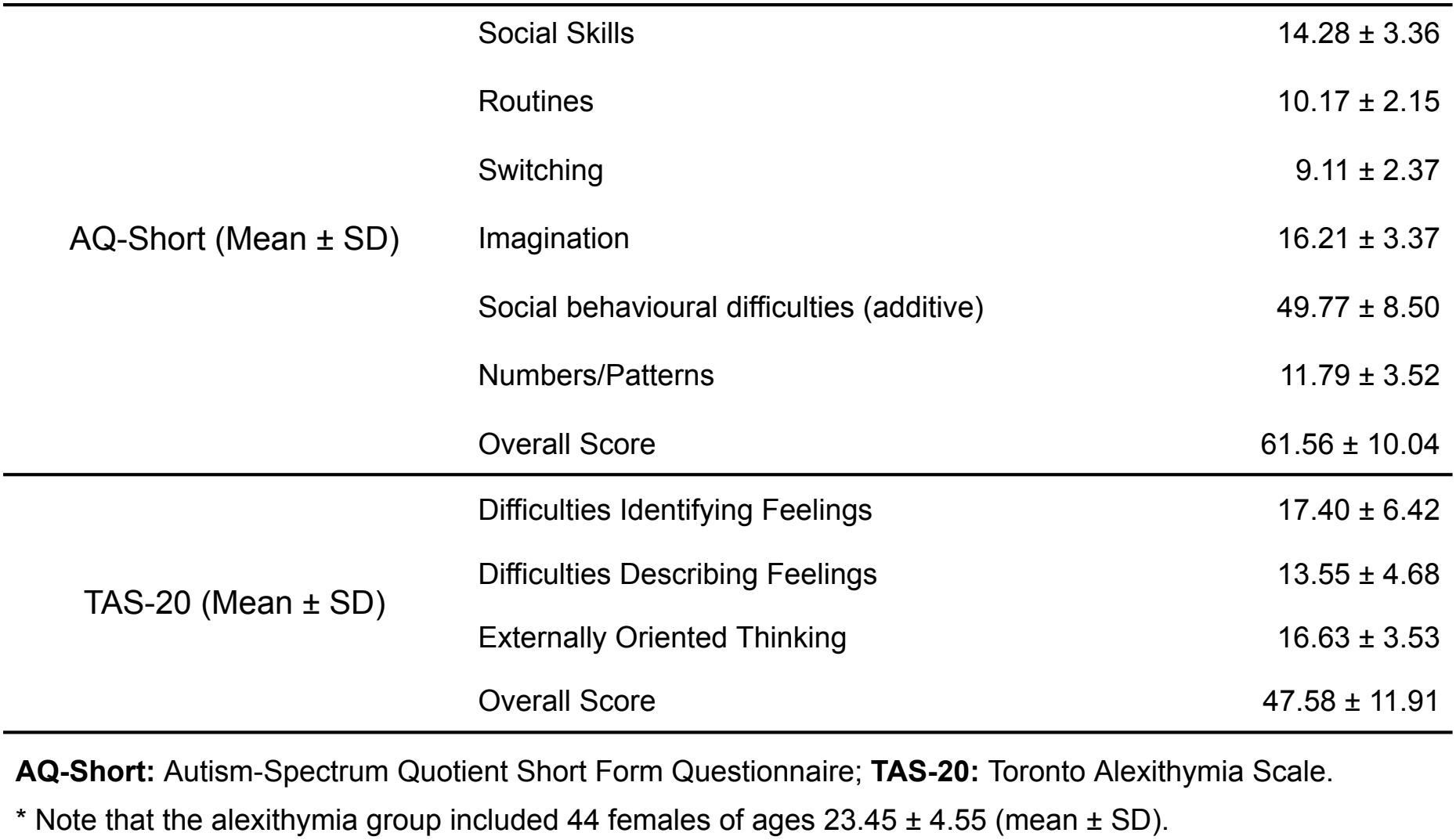
Demographic data of the guilt recollection fMRI task participants.

#### 2.2.2. Task description

During recruitment, participants were asked to provide 7 memories they felt guilty about and 7 emotionally neutral past events. The exact details of personal events remained unknown to the experimenters to ensure participants’ comfort. In this regard, participants provided 5 cues, up to 3 words each, that would enable them to identify the specific memory inside the scanner. Participants were required to supply at least one cue pertaining to the involved people, an associated abstract or concrete object and the location of the event in order to make the content of the cues comparable within and across subjects. Furthermore, participants rated how guilty they felt about a particular event and to what extent they had violated the socially accepted norms of behaviour using a 1 to 7 Likert scale (not at all - very much), for both the guilt and neutral memories. To ensure the lack of emotional valence of the neutral events, an additional question scored on a -3 to 3 Likert scale (extremely negative - extremely positive emotions) was asked probing the feelings associated with the particular memory. Only 5 of the 7 memories from each category were chosen for subsequent parts of the experiment, with the inclusion criteria being a guilt rating ≥ 4 for the guilt memories, and an emotional valence rating within the -1 to 1 range for the neutral memories.

In the week preceding the fMRI session, the participants completed a survey pertaining to the chosen memories. The participants were asked to confirm their ability to correctly identify the memories as the wording of the cues was slightly altered by the experimenters in some cases to ensure brevity. Furthermore, the participants were also prompted to rate the vividness with which they could relive the emotions associated with each event on 1 to 4 Likert scale (not vividly at all - quite vividly). Additionally, three choice-questions were asked concerning the type of location (outdoor, indoor, both), number of people involved (0-2, 3-5, >5), and the time that had passed since the event took place (≤1 year, 2-5 years, >5 years). The associated information was used as part of the task performed in the scanner, enabling the experimenters to ascertain whether the correct memory was retrieved.

Participants were familiarized with the task procedure prior to entering the scanner using a fixed set of stimuli different from the participant-specific memories to avoid any repetition suppression effects. The guilt recollection task was administered to participants with PsychoPy (version 2022.2.5; Peirce et al., 2019) using MRI-compatible goggles (VisualStim Digital, Resonance Technology Inc.) during the scan session. Behavioral responses were recorded with the right hand device from the MRI-compatible four-key button box set.

A schematic representation of the guilt recollection task is presented in ***Figure 1***. Each trial began with the presentation of the cues related to specific memories during a 10s period. The participants were instructed to relive the associated emotions upon recognising the event. In the subsequent phase, participants had 4s to answer a question regarding the location, socialness or age of the memory, before finishing the trial performing from 3 to 5 repetitions (counterbalanced across the run) of a simple magnitude judgement task in which participants had to choose which of the two numbers presented at the bottom of the screen was closer to the target number presented above.

**Figure 1.**
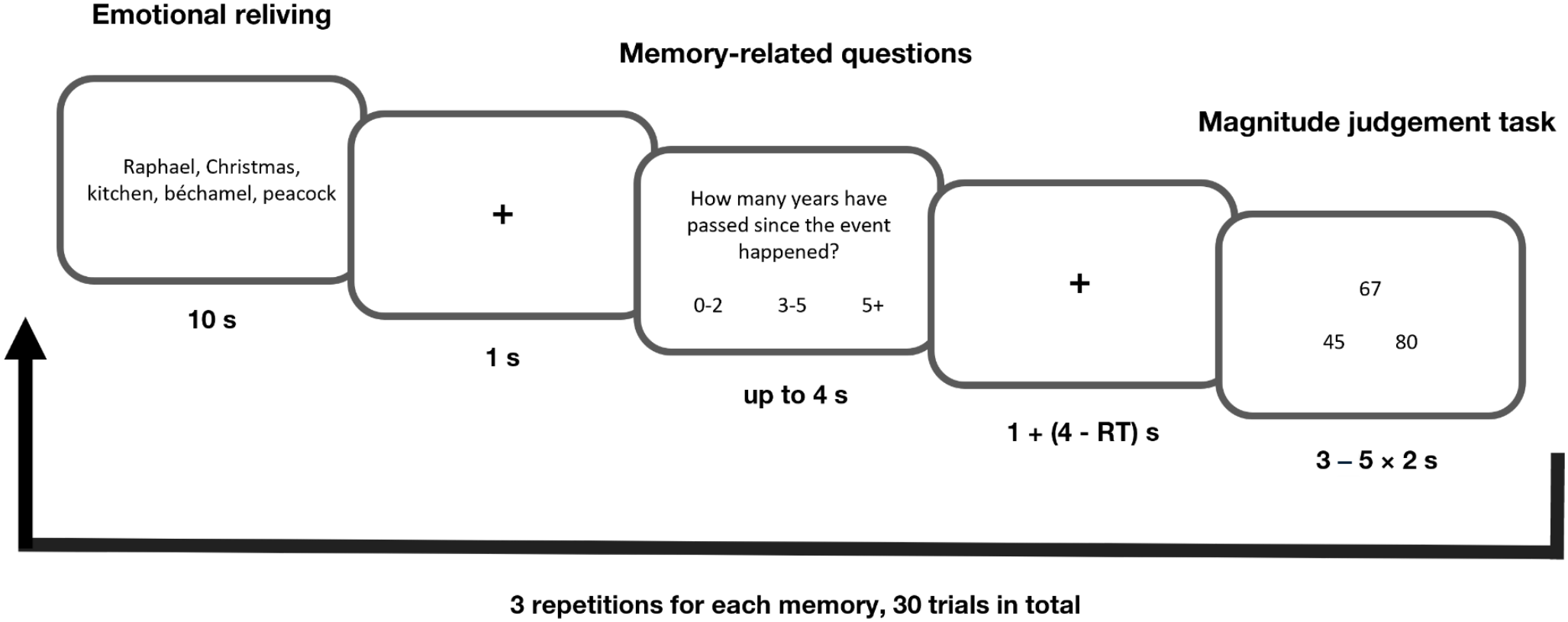
Schematic representation of the guilt recollection task. **RT:** reaction time.

Magnitude-related questions and the magnitude judgment task were included in order to shift participants’ attention from internally- to externally-focused cognition, reducing activity in the socio-emotional brain circuitry prior to the next trial. The magnitude judgement task also served as a non-semantic baseline for the imaging contrast (Binney et al., 2016). With a similar goal in mind, the guilt and neutral memories were presented in a pseudo-randomized order with no more than two consecutive examples of the same condition. All memories appeared 3 times, each time followed by a question concerning a different aspect of the event, yielding a total of 30 trials (13 min).

Right after leaving the scanner, participants were asked whether they could relive the emotions associated with each memory upon all the repetitions and the vividness of the experience. The trials in which the subject experienced difficulties performing the task were excluded from the neuroimaging analysis. An additional measure related to the approach-avoidance motivation to each event was collected (on a -3 to 3 Likert scale) by inquiring whether the participants felt like distancing themselves from the involved people, objects and places, or approaching them.

### 2.3. MRI data acquisition

Neuroimaging data was collected with a 3T General Electrics SIGNA Architect scanner. T1 MP-RAGE sequence was employed for the high-resolution structural images. The functional T2*-weighted data was collected with a multiband gradient echo-planar imaging sequence (50 axial slices collected in the interleaved order; 2.5 mm isotropic voxel; repetition time = 2s; echo time = 20.4 ms; flip angle = 90º; multiband acceleration factor = 2; left-right phase-encoding direction). 10 volumes were added at the beginning of the sequence to account for the non-steady state of the magnetic field, yielding a total scanning time of 13 min 20s.

### 2.4. MRI data preprocessing

Data preprocessing was conducted using AFNI (Cox, 1996) and FSL (Jenkinson et al., 2012) packages. The use of a custom pipeline for the task fMRI instead of the more standardized approach of fMRIprep (Esteban et al., 2019) was driven by a suboptimal performance of the latter tool in the current dataset.

Anatomical images were skull-stripped, warped to the MNI space, and segmented to obtain individual cerebrospinal fluid (CSF) masks. Task data preprocessing began with deleting the first 5 volumes to allow signal equilibration, followed by obtaining the matrix for motion correction and despiking. Afterwards, we calculated the matrices for susceptibility distortion correction, derived using two separate acquisitions with the opposite phase-encoding directions, and the co-registration to the anatomical image. Spatial transformation of the functional data was performed in one step by combining the matrices for motion and distortion correction, coregistration and normalization to the MNI space.

The subject-level analysis was performed following smoothing with a 5mm Gaussian kernel. Models were run with the pre-whitening option to account for temporal autocorrelations in the data. The nuisance regression included: motion censoring (with a separate regressor for each volume with ≥ 0.5 mm framewise displacement), 12 motion parameters (6 demeaned originals and their first-order derivatives), the CSF time course (physiological noise), and 6 polynomials (low-frequency drifts; determined with the “1 + int(D/150)” equation, where D is the sequence duration in seconds). The brain activity during each part of the paradigm (i.e. emotional reliving, answering the memory-related questions and magnitude judgement task) was modeled separately by convolving box-car responses with the canonical hemodynamic response function (HRF). The individual brain activity maps for the contrast of interest were generated by subtracting activation patterns associated with the emotional reliving of the guilt and neutral memories for the full epoch length (10s).

#### 2.4.1. Regions of interest

The subcortical regions of interest (ROIs), i.e. dorsal raphe (DR), locus coeruleus (LC) and ventral tegmental area (VTA); were delineated in MNI space using publicly available resources. Specifically, in their original articles (Beliveau et al., 2015; Betts et al., 2017), DR and bilateral LC seeds were defined in a data-driven manner using 5-HTT transporter binding maps and T1-weighted FLASH sequence, respectively. In turn, VTA seed was originally hand-drawn by experts using the established anatomical landmarks (Murty et al., 2014). Additionally, we defined two ATL ROIs for each hemisphere by using the rostral superior temporal gyrus subdivision (i.e. STG0) from Hoffman & Lambon Ralph’s work (2018), and 6mm radius spheres (MNI left: -50, 4. -10; MNI right: 57, -3, -6) as described in Zareba et al. (2024). See ***Supplementary Figure 1*** for their visual representation.

These regions were chosen as seeds for the psychophysiological interactions (PPI) analysis, which excluded motion censoring to avoid time series discontinuity. Mean time courses of seeds were extracted from the residual files of the recalculated task activity-related regressions to create the PPI specific regressors. Following deconvolution, PPI interaction terms were calculated by multiplying the time courses of neural activity with those of psychological task manipulations (i.e. reliving guilt vs. neutral memories) and reconvolving them with HRF. Subject-level analyses were conducted again, this time including the physiological and PPI terms, to generate whole-brain maps for the task-dependent connectivity effects.

### 2.5. Group-level guilt recollection fMRI task analysis

#### 2.5.1. Behavioural data

The mean values of the associated feelings of guilt, perceived social code violation, vividness of the memory recall before and during the scanning session, approach-avoidance motivation, and salience (defined as the absolute value of the reported approach-avoidance); together with accuracy and mean reaction times (RTs) for the questions regarding the memory whereabouts, were calculated for both guilt and neutral memories. Furthermore, the number of times participants could relive each memory type in the scanner was also calculated. Subsequently, permutation-based repeated measures ANCOVAs were run in R (version 4.3.0; R Core Team, 2021) using the *aovperm* function from the *permuco* package (Frossard & Renaud, 2021) with 10000 permutations, controlling for age and sex, in order to test the associations of the aforementioned variables with alexithymia and autism and its interactions with memory type (within-subject condition). This approach was repeated when testing the differences of vividness across each memory type before and during the task execution. Lastly, permutation-based linear regression models using the *lmperm* function of the *permuco* package (Frossard & Renaud, 2021) with 10000 permutations, were performed to analyse the associations of alexithymia and autism with the mean emotional valence of the neutral memories, and the accuracy and mean RTs for the magnitude judgement task. A false discovery rate (FDR < 0.05) was applied to account for the number of behavioural measures tested with each of the ASD and alexithymia domains. The data of one participant was excluded from the memory-related part of the analysis of accuracy and mean RTs due to the use of incorrect response buttons, while another three were excluded from the arithmetic-related part for the same reasons.

#### 2.5.2. Neuroimaging data

Whole-brain analysis of the neuroimaging data was conducted in AFNI (Cox, 1996). *3dMVM* models (Chen et al., 2014) were used to test the associations of both task-dependent brain activity and connectivity patterns with alexithymia and autism scores, controlling for age and sex as covariates. Voxel-level thresholding was set at a p < 0.001 level, while cluster-level family-wise error rate correction (FWE < 0.05) was performed to account for multiple comparisons.

#### 2.5.3. Mediation analyses

As alexithymia and autism traits are positively correlated despite being distinct constructs (Cuve et al., 2022), we employed mediation models to examine whether their associated neuroimaging findings were independent. Starting with the autism traits, we firstly used linear regression models to calculate how these domains were associated with the alexithymia scores and related neuroimaging results. Age and sex were added as regressors in all models. As we tested associations with multiple neuroimaging patterns, false discovery rate (FDR < 0.05) was used to control for multiple comparisons. Following the suggestion of Baron & Kenny (1986), only the resulting significant findings were employed in the elaboration of the mediation models, as no mediation effect would be found between unrelated variables. Meditations were tested using R’s *mediation* package (Tingley et al., 2014). The same procedure was followed to examine if alexithymia traits mediated the relationship between autism domains and the related neuroimaging findings.

## 3. Results

### 3.1. Behavioural results

The switching domain (AQ-Short) predicted the vividness of the guilt memories when accounting for acquisition time (F = 11.0798, p_FDR_ = 0.0036, ***Figure 2.A***). Specifically, the vividness of guilt memories relived during the scanning session increased with the switching scores. The opposite, yet blunted, association was found when participants recalled the memories prior to the fMRI session.

As for the alexithymia traits, we observed a significant positive association between EOT and the emotional valence of neutral memories (t = 2.7062, p_FDR_ = 0.0288, ***Figure 2.B***), that was nominally replicated for overall alexithymia scores (t = 2.0432, p = 0.0486, p_FDR_ = 0.1458). Additionally, the repeated measures ANCOVA predicted a nominal increase in the salience of the memories, irrespective of the memory type, for higher alexithymia severity (F = 4.930, p = 0.0291, p_FDR_ = 0.2208) (see ***Supplementary Figure 2***). Full results for the analyses of the behavioural data are available in ***Supplementary Tables 1-4***.

**Figure 2.**
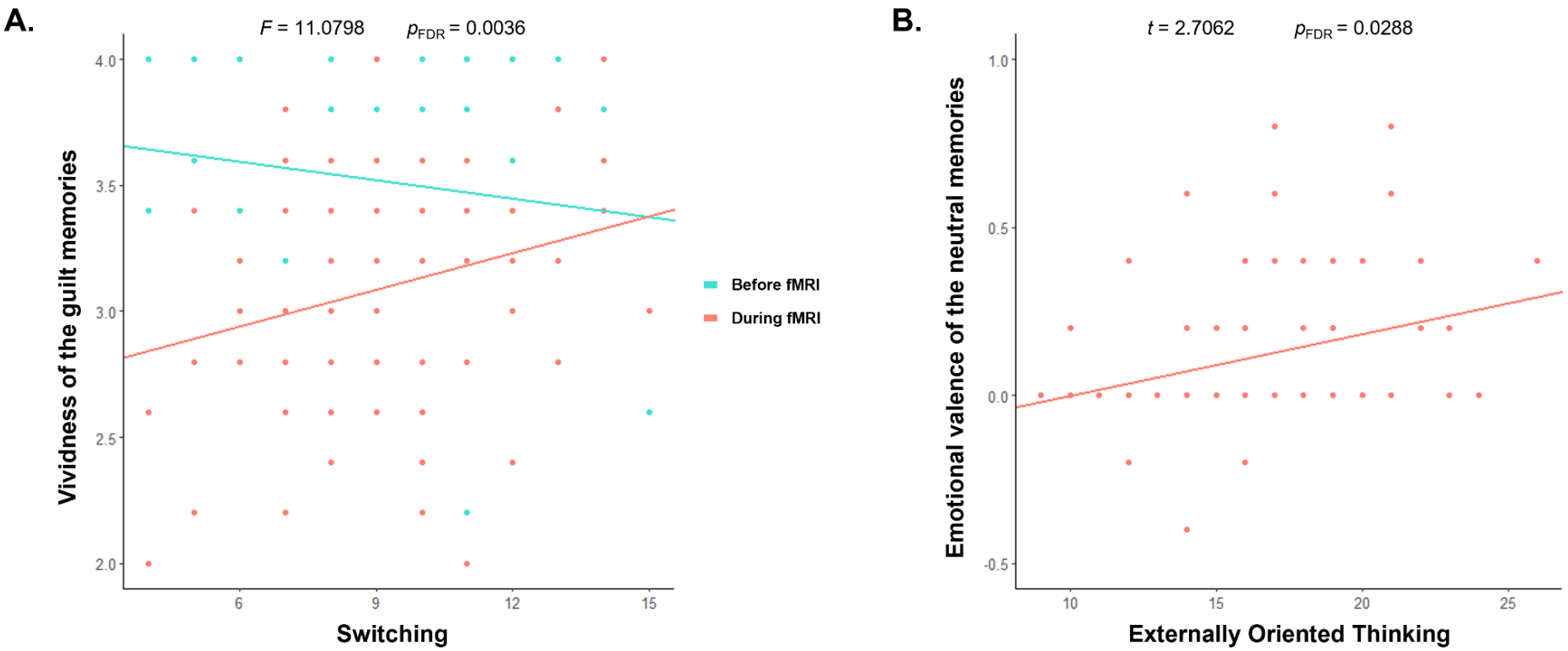
Significant associations from the analyses of the behavioural data from with the fMRI guilt recollection task, controlling for age and sex. Association between: **A.)** switching (AQ-Short) and the vividness of the guilt memories; and **B.)** externally oriented thinking (TAS-20) and the emotional valence of the neutral memories.

### 3.2. Neuroimaging results

Individuals with higher scores in the imagination scale (AQ-Short) displayed diminished activity of the right postcentral gyrus (see ***Table 2***). No significant associations with brain activity were found for any of the alexithymia scales.

Regarding the task-dependent functional connectivity (PPI) analyses, multiple autism traits were associated with diminished functional connectivity (see ***Table 2***). In specific, the couplings of the right sATL with the right superior frontal gyrus (SFG), and of the VTA with the bilateral posterior cingulate cortex (PCC), were associated with the social skills domain, while the coupling of the VTA with the right hippocampus was related to the numbers/patterns domain. Furthermore, higher overall autism scores were linked to diminished functional connectivity between the left rostral superior temporal gyrus (rSTG) and the ipsilateral postcentral gyrus. Lastly, regarding alexithymia, DIF was associated with disconnectivity between the right rSTG and the left precuneus. A visual representation of these findings is provided in ***Figure 3***. Scatter plots for the individual subject data are available in ***Supplementary Figure 3***.

**Table 2.** Significant associations of alexithymia and autism scores with the task-dependent functional connectivity (PPI) and task-evoked activity values.

| **Domain** |  | **Seed** | **MNI** |  |  | **Location** | **Voxels** | **F-stat** | **Pearson's R** | **Confidence Interval (95%)** | **Cohen's d** |
|  |  |  | **x** | **y** | **z** |  |  |  |  |  |  |
|---|---|---|---|---|---|---|---|---|---|---|---|
| **Task-evoked activity** |  |  |  |  |  |  |  |  |  |  |  |
| Autism | Imagination |  | 40 | -34 | 56 | R Postcentral Gyrus | 46 | 24.32 | -0.4894 | -0.645 ; -0.295 | -1.1224 |
| **Task-dependent functional connectivity (PPI)** |  |  |  |  |  |  |  |  |  |  |  |
| Autism | Social Skills | R sATL<sup>a</sup> | 16 | 52 | 38 | R Superior Frontal Gyrus | 25 | 20.85 | -0.5383 | -0.682 ; -0.355 | -1.2775 |
|  |  | VTA | -8 | -46 | 28 | B Posterior Cingulate Cortex | 53 | 24.33 | -0.61 | -0.735 ; -0.445 | -1.5396 |
|  | Numbers / patterns | VTA | 20 | -18 | -12 | R Hippocampus | 28 | 26.73 | -0.5732 | -0.708 ; -0.398 | -1.399 |
|  | Overall score | L rSTG<sup>b</sup> | -24 | -30 | 70 | L Postcentral Gyrus | 23 | 26.91 | -0.5256 | -0.672 ; -0.339 | -1.2356 |
| Alexithymia | DIF | R rSTG<sup>b</sup> | -10 | -56 | 28 | L Precuneus | 28 | 36.12 | -0.601 | -0.730 ; -0.430 | -1.5039 |

**DIF:** Difficulty Identifying Feelings; **MNI:** Montreal Neurological Institute; **R:** right; **L:** left; **B:** bilateral; **sATL:** superior Anterior Temporal Lobe; **VTA:** Ventral Tegmental Area; **rSTG:** rostral Superior Temporal Gyrus.
<sup>a</sup> MNI (57, -3 -6) as described by Zareba et al. (2024).
<sup>b</sup> This seed pertains to the STG0 subdivision as described in the work by Hoffman & Lambon-Ralph (2018).

**Figure 3.**
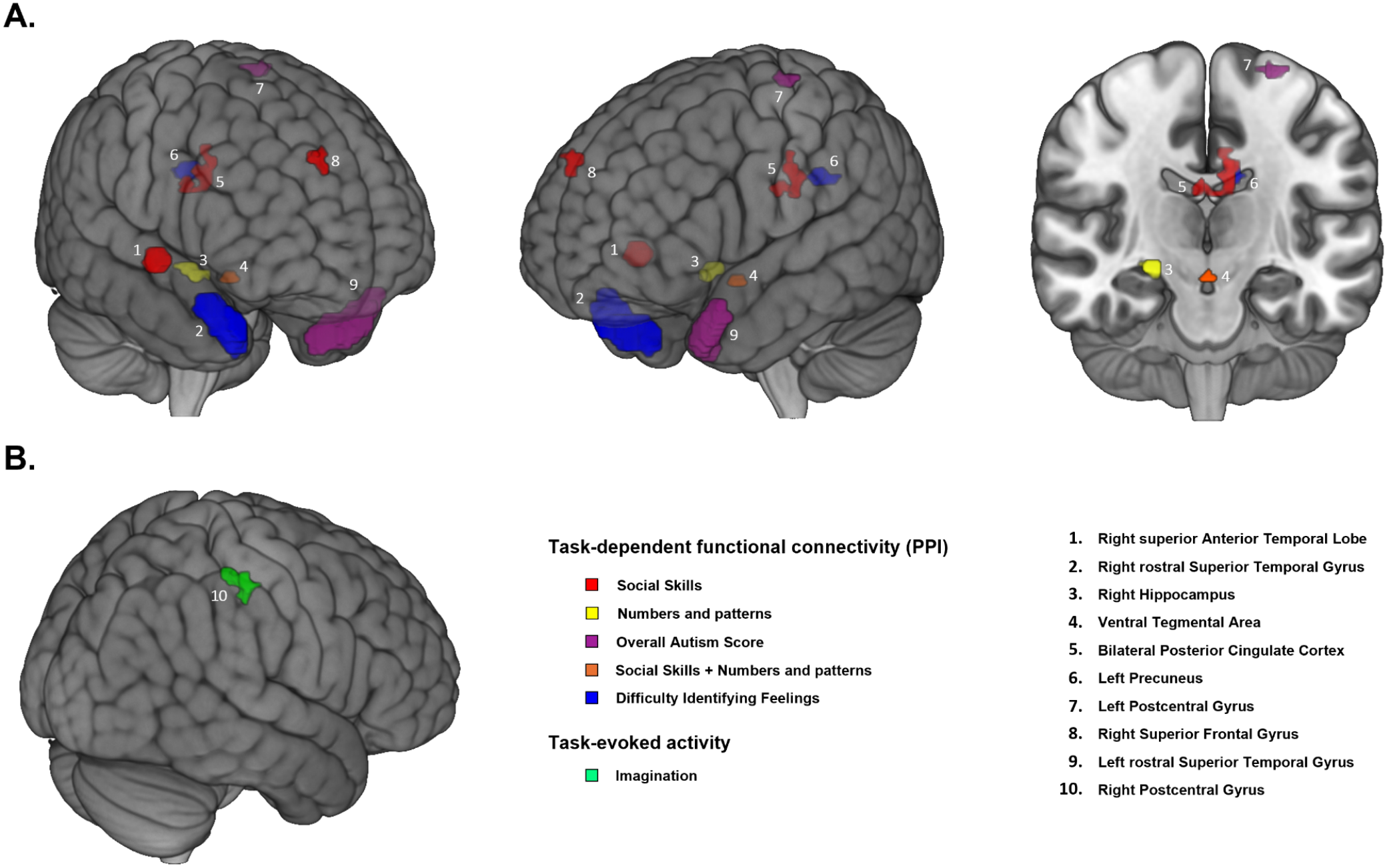
Visual representation of the significant neuroimaging findings. **A.)** Task-dependent functional connectivity (PPI) findings. **B.)** Task-evoked activity findings.

### 3.3. Mediation models

Starting with the mediation models aiming to test whether alexithymia mediated autism-related findings, we observed that only the social skills-related PPI findings were associated with alexithymia traits (i.e. right sATL-SFG; VTA-PCC couplings). Additionally, subsequent linear regression models found that the social skills domain was positively correlated with all alexithymia’s domains except EOT (for full results see ***Supplementary Tables 5-6***). Consequently, only these significant findings were employed to elaborate the alexithymia mediation models. Significant mediation effects emerged for DDF and overall alexithymia scores, which respectively mediated the associations between social skills and the diminished functional connectivity of the right sATL-SFG (p = 0.023), and VTA-PCC (p = 0.046) couplings (see ***Figure 4***).

The same procedure was followed to elaborate the mediation models aiming to test whether autism traits mediated alexithymia-related findings. No significant autism-related mediation effects were found. Full results are available in ***Supplementary Table 7***. Paired observations plots for the data used in the models with significant mediation effects can be seen in ***Supplementary Figure 4***, while the rest are available in ***Supplementary Figure 5***.

**Figure 4.**
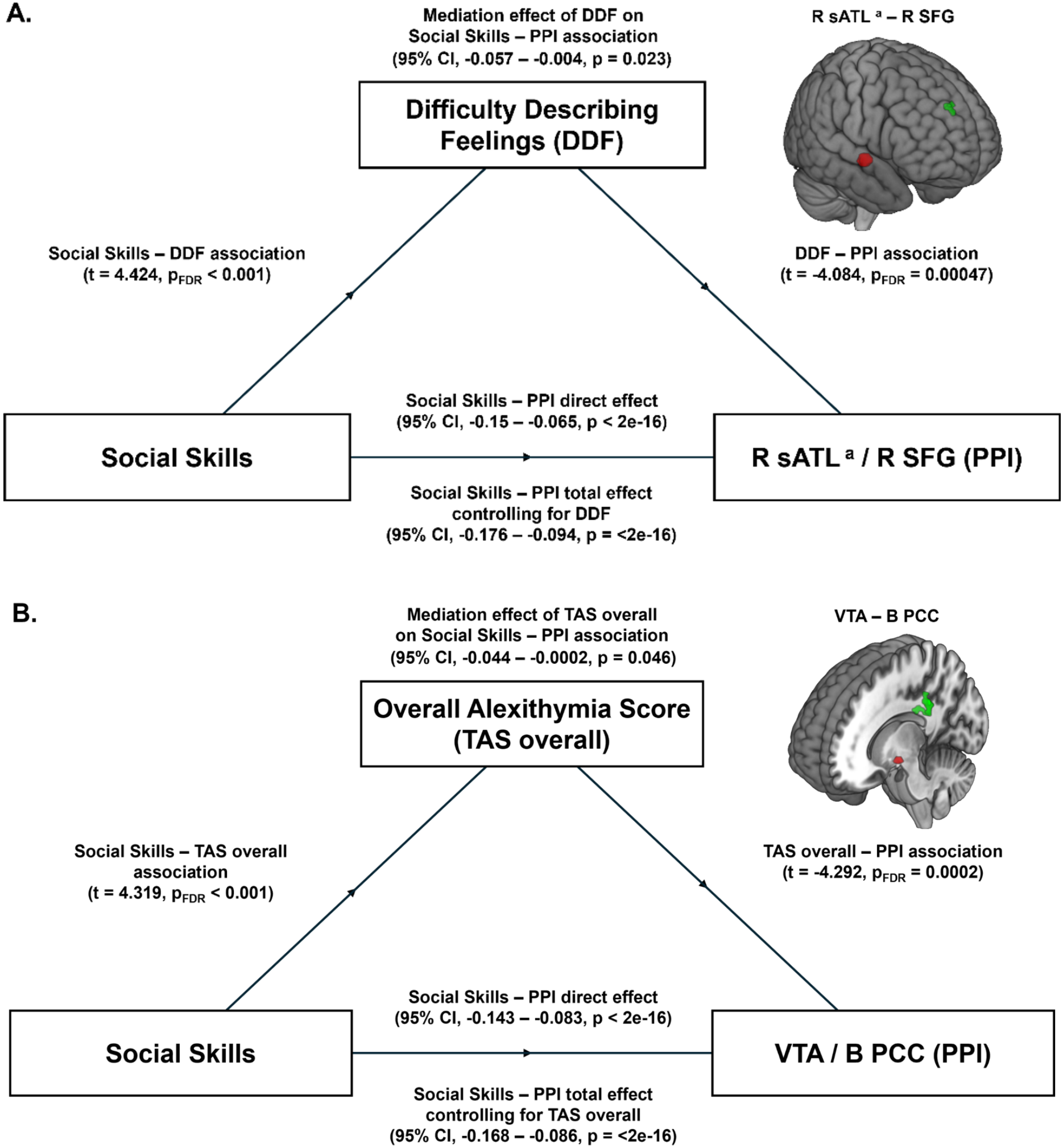
Mediation effects of difficulty describing feelings and overall alexithymia (TAS-20) on the association between social skills domain (AQ-Short) and task-dependent functional connectivity (PPI). **A.)** Difficulty Describing Feelings plot for the PPI between right superior anterior temporal lobe (R sATL) and right superior frontal gyrus (R SFG). **B.)** Overall alexithymia mediation plot for the PPI between the ventral tegmental area (VTA) and the bilateral posterior cingulate cortex (B PCC). **TAS:** Toronto Alexithymia Scale. ^**a**^ MNI (57, -3, -6) as described by Zareba et al. (2024).

## 4. Discussion

The current study aimed to deepen the understanding of alterations in the processing of social feelings in ASD and alexithymia. To this end, we collected the data of 75 healthy young adults using a fMRI task that elicited social feelings through recall of autobiographical guilt-related memories, with statistically significant findings emerging at both behavioural and neural levels.

Firstly, we observed increased vividness of guilt memories relived inside the scanner in individuals with diminished attention switching. Difficulties in this domain have been linked to poorer emotion regulation outcomes (Lu et al., 2025), with personal distress playing an important mediating role (Sönmez & Jordan, 2026). Our results suggest that this could also hold true for these individuals in the demanding context of reliving self-blaming emotions inside the fMRI scanner. Regarding alexithymia, our finding of ascribing more positive valence to neutral memories at higher EOT expands upon the findings of Rigby et al. (2020) by suggesting that the EOT-associated emotion evaluation inaccuracy may also extend to neutral stimuli.

As per the neuroimaging findings, autism traits were associated with a reduction of both activity and functional connectivity. Our results of reduced rSTG connectivity with the postcentral gyrus align with the previous literature suggesting that the sensory processing difficulties observed in ASD may be linked to the reduced functional connectivity density and stability of the somatosensory cortex (Lee et al., 2016; Xuan et al., 2026). However, contrary to our findings, Fittipaldi et al. (2023) reported an overactivation of the right postcentral gyrus in autistic individuals while experiencing envy, another complex social feeling. This apparent discrepancy could be explained by a preserved proneness to experiencing envy (Fittipaldi et al., 2023), in contrast to guilt (Davison et al., 2017; Ip et al., 2026). Of note, Ip et al. (2026) identified two overlapping regions in the right frontal pole, similar to the area where we observed decreased task-coupling with the sATL, whose functional connectivity with the precuneus and right SFG mediated the decrease in guilt-proneness. Taken together, our findings suggest that the altered processing of self-blaming emotions in autism may partially stem from a diminished integration of socio-conceptual knowledge, represented in temporal areas, with regions involved in mentalization, interpersonal communication and the embodiment of emotions. On a different note, we observed diminished VTA connectivity with hippocampus and PCC linked to higher autistic traits. VTA innervation of the hippocampus strengthens the encoding of new information (Elliott et al., 2022; Kafkas & Montaldi, 2015), while dopaminergic input to the PCC has been deemed necessary for memory consolidation (de Landeta et al., 2022). Therefore, our findings could implicate altered dopaminergic modulation of episodic memory associated with higher autistic traits, possibly reflecting differences in motivational processes (Sinza et al., 2026).

Regarding alexithymia, DIF was associated with diminished connectivity between the right rSTG and left precuneus. This aligns with previously reported functional and structural alterations of precuneus linked to difficulties in cognitive processing of emotions, and with the reduced interoceptive and emotional awareness observed in alexithymia (Goerlich-Dobre et al., 2015; Li et al., 2024; van der Velde et al., 2013). Furthermore, in our study, alexithymia (i.e. DDF and overall severity) emerged as a mediator of the PPI findings associated with the social skills domain. Alexithymia has been strongly linked to poorer social competence in non-autistic populations (Lumley et al., 1996; Scheerer et al., 2021), while also mediating the association between ASD and diminished social skills (Scheerer et al., 2021). Therefore, our results expand the literature by providing the neural basis of these findings, supporting the argument that socio-emotional difficulties associated with autism traits may partially stem from alexithymia (Cuve et al., 2022; Kinnaird et al., 2019).

As for the limitations, our research was conducted on participants gathered from subclinical populations. Therefore, the clinical interpretability of the results is limited. Future studies are encouraged to investigate whether our findings are replicable in diagnosed populations. Additionally, the nature of the self-blaming task required participants to be able to consciously experience strong feelings of guilt, which may limit generalization across the entire ASD spectrum.

In conclusion, our findings suggest that ASD modulates guilt-processing within socio-conceptual and monoaminergic neuromodulatory brain networks. Crucially, these alterations appear largely independent from alexithymia, with the exception of those related to the social skills domain, highlighting the need to account for alexithymia-related effects when examining social difficulties in ASD.

## Acknowledgment

This publication forms part of the following research projects awarded to MV: Grant PID2021-127516NB-I00, RYC2019-028370-I and PID2025-175228NB-I00 funded by MICIU/AEI/10.13039/501100011033 and by “ERDF/EU” and “ESF Investing in your future”. Grant CIAICO/2021/088 funded by Conselleria de Educación, Universidades y Empleo and Grant UJI-B2022-55 funded by Universitat Jaume I.

MIM: Scholarship FPU24/03090 funded by MICIU/AEI/10.13039/501100011033.

## Disclosure

The authors report there are no competing interests to declare.

## Data availability statement

The guilt recollection task and the neuroimaging analysis scripts are available on the following GitHub repository: https://github.com/mrzareba/10.1016-j.pnpbp.2026.111679/. ROIs for the functional analysis and unthresholded statistical maps generated for this study are available on the following NeuroVault repository: https://neurovault.org/collections/HSONTSWT/.

## Ethical statement

All the procedures followed were in accordance with the ethical standards of the responsible committee on human experimentation (institutional and national) and with the Declaration of Helsinki (1975), and the applicable revisions at the time that this research was underway. Informed consent to be included in the study was obtained from all the participants. The study protocol was approved by the Universitat Jaume I Ethics Committee (CEISH/07/2022).

## CRediT author statement

MIM: Conceptualization, Investigation, Formal analysis, Writing - Original Draft, Visualization.

IGG: Investigation, Review & Editing.

MRZ: Supervision, Conceptualization, Investigation, Methodology, Formal analysis, Writing - Review & Editing.

MV: Supervision, Conceptualization, Investigation, Writing - Review & Editing, Funding acquisition.

## Notes

### Competing Interest Statement

The authors have declared no competing interest.

### Summary of Updates

Abstract typo corrected: instead of frontal pole it should have said temporal pole. Additionally, the data availability statement has been updated.

