## Supplementary Material for "Alexithymia mediates the altered neural processing of autobiographical guilt memories associated with social difficulties in autism"

### Task description:

During recruitment, participants were asked to provide 7 memories they felt guilty about and 7 emotionally neutral past events. The exact details of personal events remained unknown to the experimenters to ensure participants’ comfort. In this regard, participants provided 5 cues, up to 3 words each, that would enable them to identify the specific memory inside the scanner. Participants were required to supply at least one cue pertaining to the involved people, an associated abstract or concrete object and the location of the event in order to make the content of the cues comparable within and across subjects. Furthermore, participants rated how guilty they felt about a particular event and to what extent they had violated the socially accepted norms of behaviour using a 1 to 7 Likert scale (not at all - very much), for both the guilt and neutral memories. To ensure the lack of emotional valence of the neutral events, an additional question scored on a -3 to 3 Likert scale (extremely negative - extremely positive emotions) was asked probing the feelings associated with the specific memory. Only 5 of the 7 memories from each category were chosen for subsequent parts of the experiment, with the inclusion criteria being a guilt rating ≥ 4 for the guilt memories, and an emotional valence rating within the -1 to 1 range for the neutral memories.

In the week preceding the fMRI session, the participants completed a survey pertaining to the chosen memories. The participants were asked to confirm their ability to correctly identify the memories as the wording of the cues was slightly altered by the experimenters in some cases to ensure brevity. Furthermore, the participants were also prompted to rate the vividness with which they could relive the emotions associated with each event on 1 to 4 Likert scale (not vividly at all - quite vividly). Additionally, three choice-questions were asked concerning the type of location (outdoor, indoor, both), number of people involved (0-2, 3-5, >5), and the time that had passed since the event took place (≤1 year, 2-5 years, >5 years). The associated information was used as part of the task performed in the scanner, enabling the experimenters to ascertain whether the correct memory was retrieved.

Participants were familiarized with the task procedure prior to entering the scanner using a fixed set of stimuli different from the participant-specific memories to avoid any repetition suppression effects. Behavioural responses were recorded with the right-hand device from the MRI-compatible four-key button box set.

Magnitude-related questions and the magnitude judgment task were included in order to shift participants’ attention from internally- to externally-focused cognition, reducing activity in the socio-emotional brain circuitry prior to the next trial. The magnitude judgement task also served as a non-semantic baseline for the imaging contrast. With a similar goal in mind, the guilt and neutral memories were presented in a pseudo-randomized order with no more than two consecutive examples of the same condition. All memories appeared 3 times, each time followed by a question concerning a different aspect of the event, yielding a total of 30 trials (13 min).

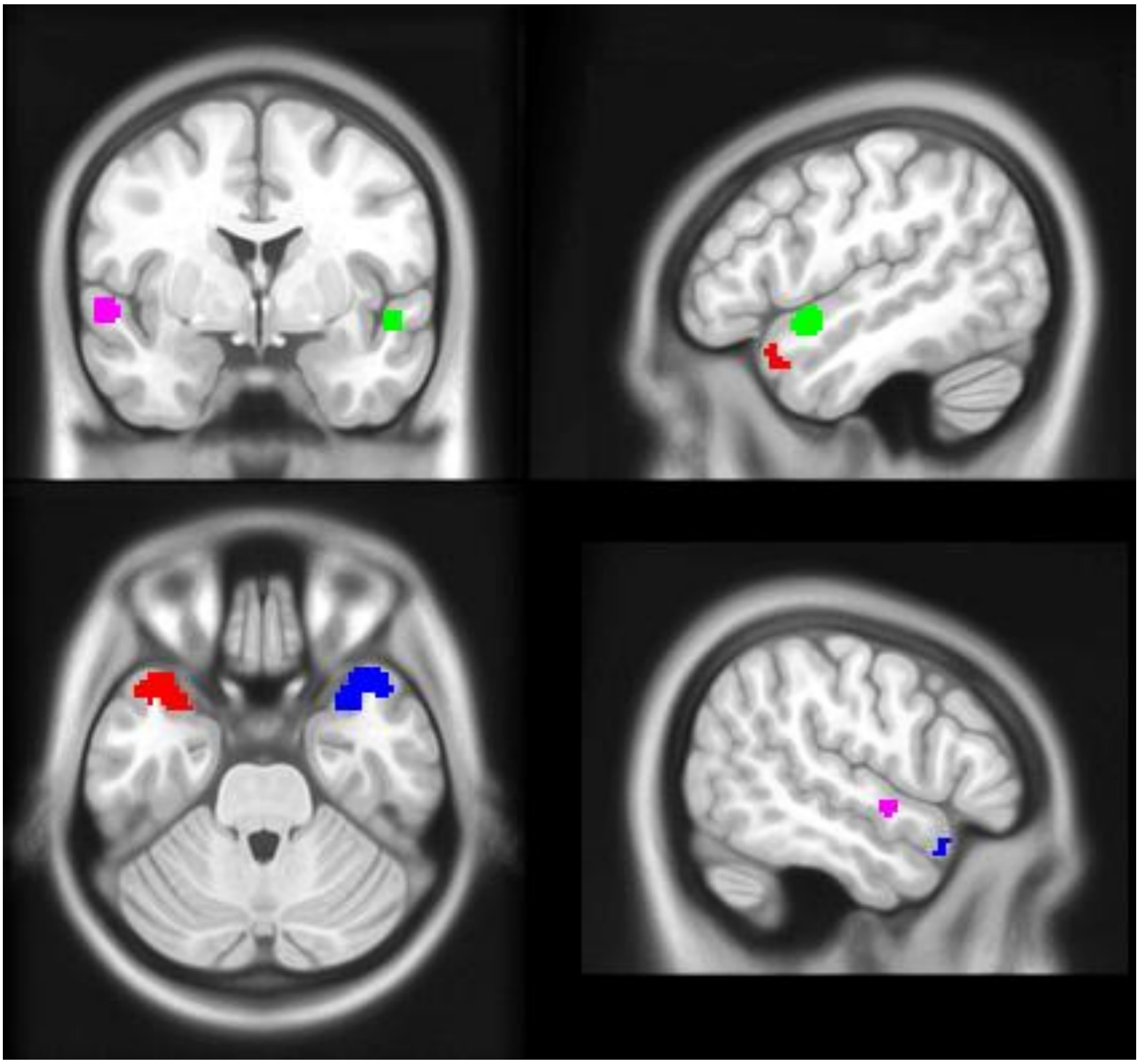

**Supplementary Figure 1. Representation of the ATL seeds employed in our study.** Red: left rSTG; Green: left sATL; Blue: right rSTG; Purple: right sATL. MNI coordinates for the slices: left (-50, 0, -29); right (52, 0, -29).
**rSTG** refers to the superior temporal gyrus subdivisions described as STG0 in the work by Hoffman and Lambon-Ralph (2018).
**sATL** refers to the 6mm radius spheres (MNI left: -50, 4, -10; MNI right: 57, -3, -6) described in Zareba et al. (2024).

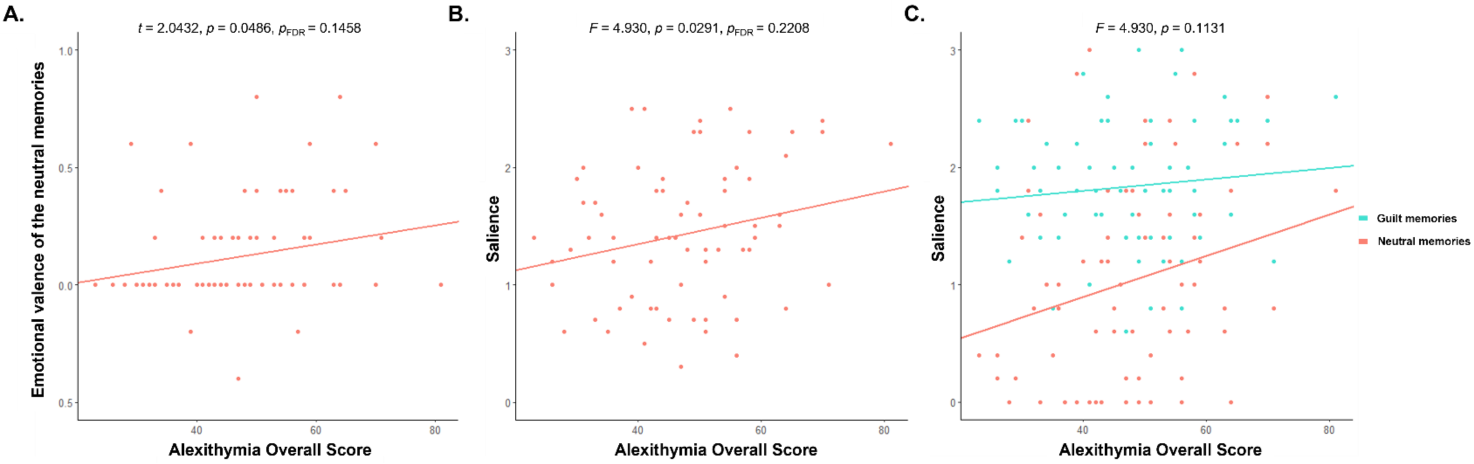



**Supplementary Figure 2. Nominal associations from the analyses of the behavioural data associated with the fMRI guilt recollection task, accounting for age and sex**. Associations of Overall Alexithymia Score with **A.)** the emotional valence of the neutral memories; **B.)** salience of the memories, irrespective of the memory type; **C.)** salience of the memories, accounting for the memory type.

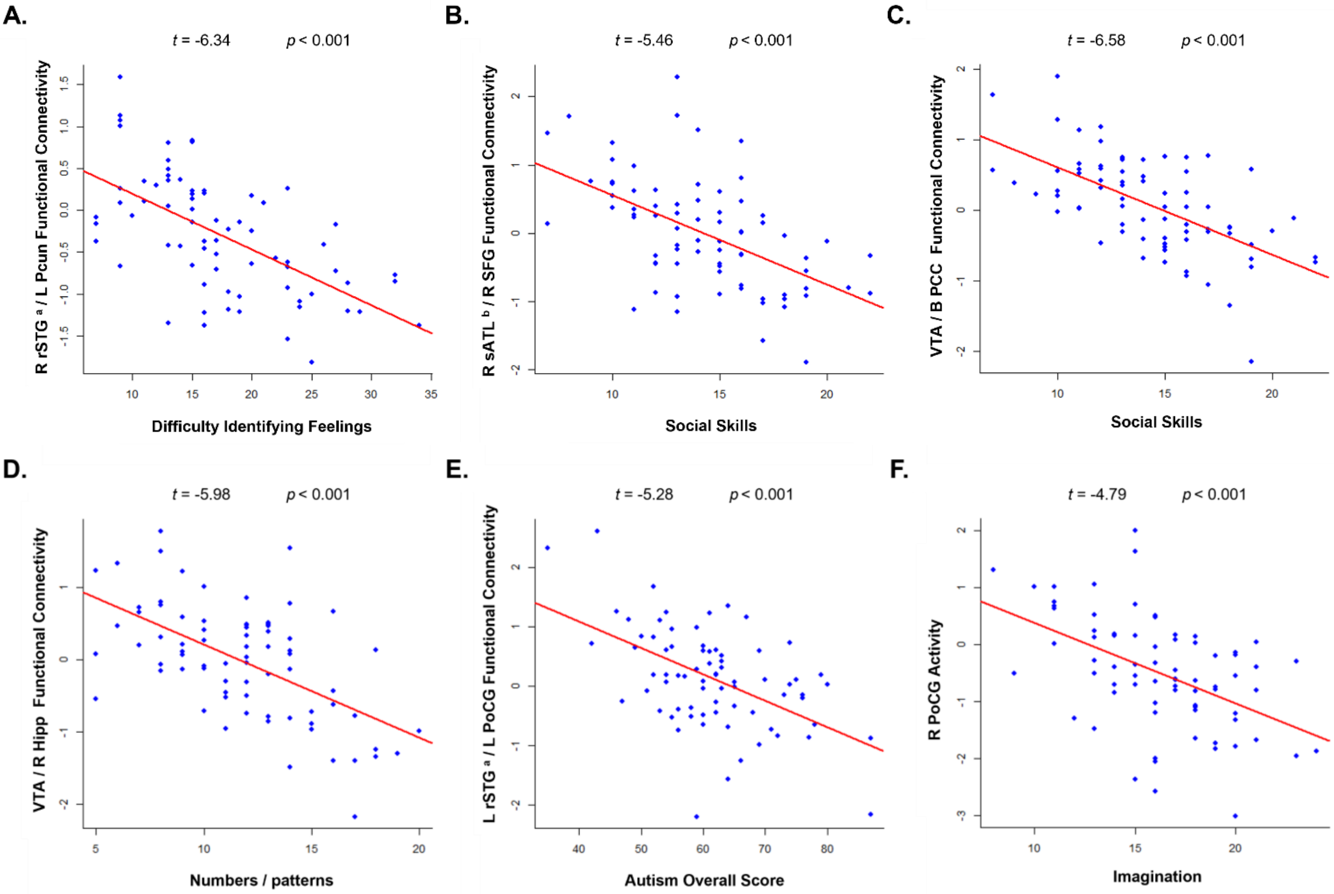



**Supplementary Figure 3. Scatter plots for the significant neuroimaging findings.** Significant associations between task-dependent functional connectivity (PPI) values and **A.)** Difficulty Identifying Feelings, **B-C.)** Social Skills, **D.)** Numbers/patterns, and **E.)** Overall Autism Score. Significant association between task-evoked activity and **F.)** Imagination.

**R:** Right; **L:** Left; **B:** Bilateral; **rSTG:** rostral Superior Temporal Gyrus; **Pcun:** Precuneus; **sATL:** superior Anterior Temporal Lobe; **SFG:** Superior Frontal Gyrus; **VTA:** Ventral Tegmental Area; **PCC:** Posterior Cingulate Cortex; **Hipp:** Hippocampus; **PoCG:** Postcentral Gyrus.

[a] This ROI pertains to the STG0 subdivision as described in the work by Hoffman and Lambon-Ralph (2018).

[b] MNI (57, -3, -6) as described by Zareba et al. (2024).

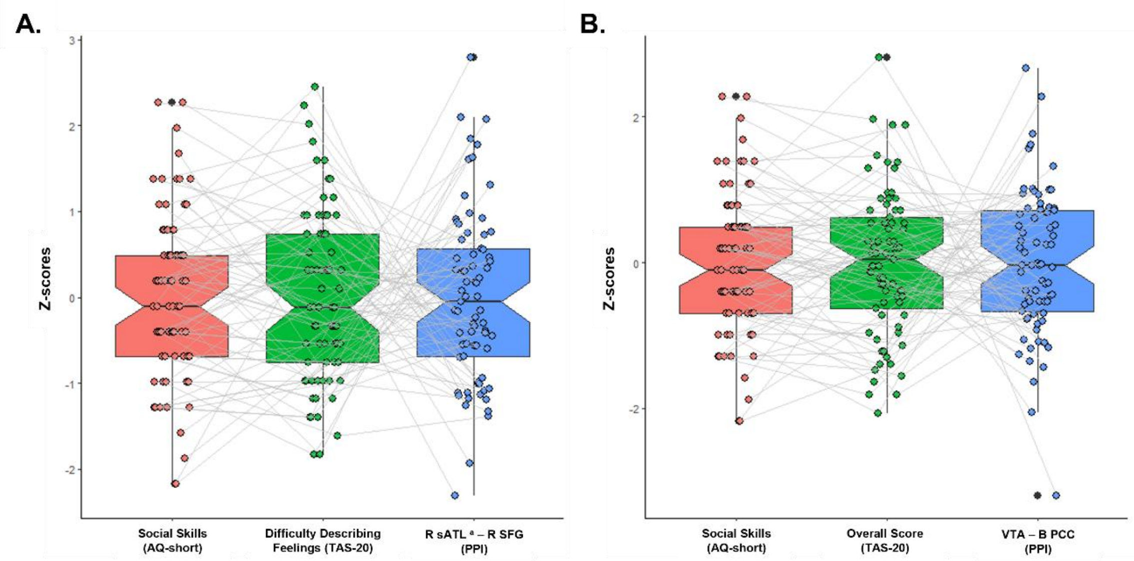



**Supplementary Figure 4. Standardised (z-score) paired observations plots for the significant mediation models.** **AQ:** Autism-Spectrum Quotient Short Form Questionnaire for Adults; **TAS:** Toronto Alexithymia Scale; **PPI:** task-dependent functional connectivity; **R:** right; **B:** bilateral; **sATL:** superior Anterior Temporal Lobe; **SFG:** Superior Frontal Gyrus; **VTA:** Ventral Tegmental Area; **PCC:** Posterior Cingulate Cortex.

[a] MNI (57, -3, -6) as described by Zareba et al. (2024).

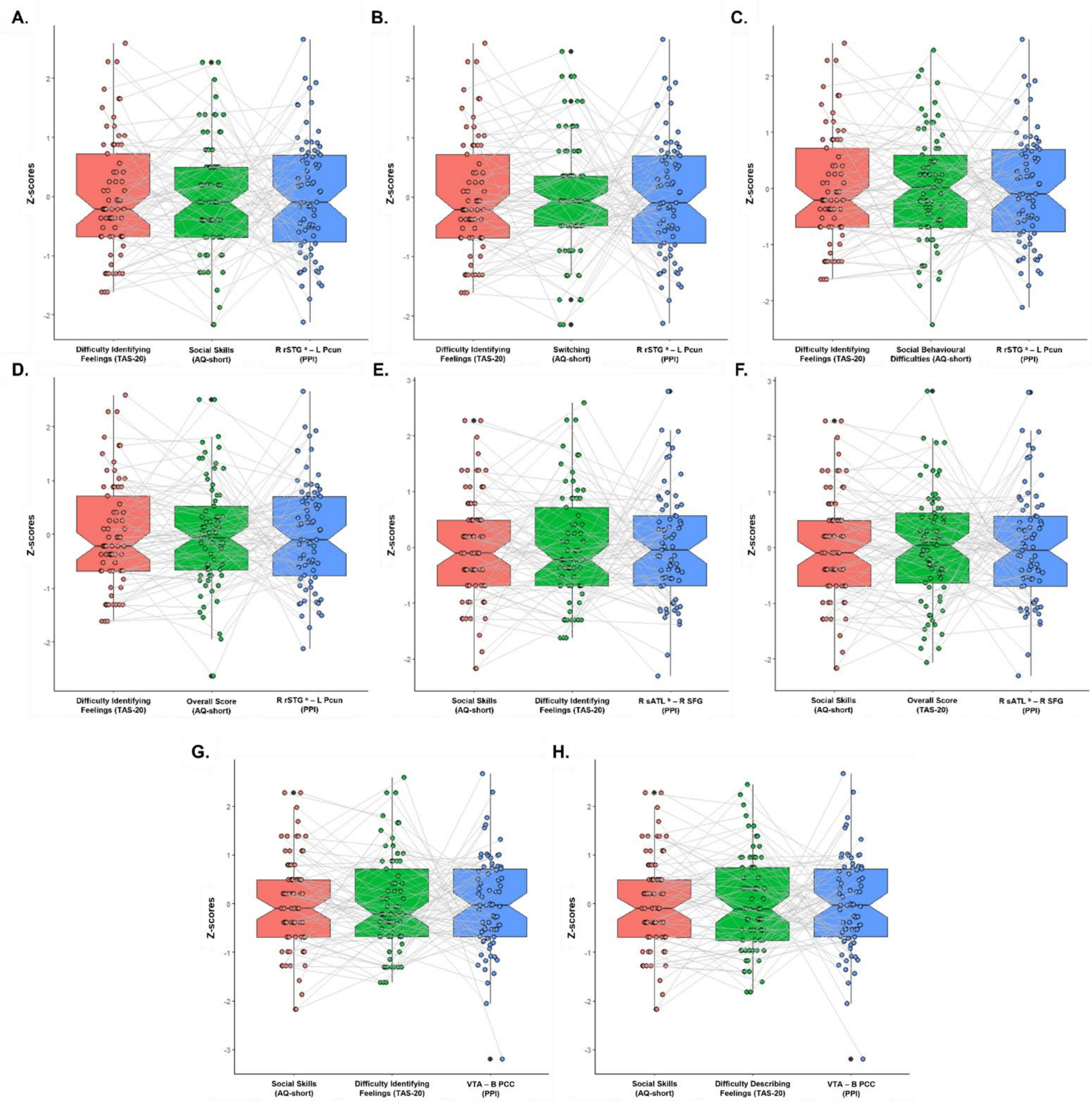


**Supplementary Figure 5. Standardised (z-score) paired observations plots for the non-significant mediation models.** **TAS:** Toronto Alexithymia Scale; **AQ:** Autism-Spectrum Quotient Short Form Questionnaire for Adults; **PPI:** task-dependent functional connectivity; **R:** right; **L:** left; **B:** bilateral; **rSTG:** rostral Superior Temporal Gyrus; **Pcun:** Precuneus; **sATL:** superior Anterior Temporal Lobe; **SFG:** Superior Frontal Gyrus; **VTA:** Ventral Tegmental Area; **PCC:** Posterior Cingulate Cortex.

[a] This ROI pertains to the STG0 subdivision as described in the work by Hoffman and Lambon-Ralph (2018).

[b] MNI (57, -3 -6) as described by Zareba et al. (2024).

**Supplementary Table 1.**

Results of the ANCOVA analysis for the behavioural data from the fMRI guilt recollection task using memory type as a within-subject variable

| **Domains** | | **Guilt ratings** | | | **Social code ratings** | | | **Recalls** | | | **Approach-avoidance motivation** | | | **Salience** | | | **Accuracy** | | | **Mean RT** | | | **Mean correct RT** | | |
|---|---|---|---|---|---|---|---|---|---|---|---|---|---|---|---|---|---|---|---|---|---|---|---|---|---|
| | | ***F* stat** | ***p* value** | **FDR** | ***F* stat** | ***p* value** | **FDR** | ***F* stat** | ***p* value** | **FDR** | ***F* stat** | ***p* value** | **FDR** | ***F* stat** | ***p* value** | **FDR** | ***F* stat** | ***p* value** | **FDR** | ***F* stat** | ***p* value** | **FDR** | ***F* stat** | ***p* value** | **FDR** |
| TAS overall score | main effect | 0.31698 | 0.5785 | 0.8073 | 0.2522 | 0.6055 | 0.8073 | 0.95139 | 0.3275 | 0.655 | 3.74489 | 0.0552 | 0.2208 | 4.930 | **0.0291** * | 0.2208 | 1.3975 | 0.2404 | 0.641 | 0.03696 | 0.8474 | 0.9651 | 0.002152 | 0.9651 | 0.9651 |
| | memory type | 270.52884 | **0.0001** *** | **0.0008** *** | 7.7895 | **0.0062** ** | **0.0124** * | 5.10636 | **0.0247** * | **0.0329** * | 0.59598 | 0.4471 | 0.4471 | 13.505 | **0.0007** *** | **0.0028** ** | 1.6182 | 0.2075 | 0.2371 | 8.24482 | **0.0062** ** | **0.0124** * | 5.328754 | **0.0244** * | **0.0329** * |
| | x memory | 0.36961 | 0.5560 | 0.7413 | 1.3251 | 0.2515 | 0.6696 | 2.85626 | 0.0911 | 0.4524 | 0.00415 | 0.9470 | 0.947 | 2.608 | 0.1131 | 0.4524 | 0.1314 | 0.7204 | 0.8233 | 0.95854 | 0.3348 | 0.6696 | 0.599345 | 0.4377 | 0.7003 |
| Difficulty Identifying Feelings | main effect | 3.52840 | 0.0694 | 0.1714 | 1.2928 | 0.2560 | 0.3579 | 1.26342 | 0.2684 | 0.3579 | 3.0982500 | 0.0857 | 0.1714 | 3.507 | 0.0610 | 0.1714 | 4.8336 | 0.0286 | 0.1714 | 0.0002258 | 0.9874 | 0.9874 | 0.02016 | 0.8915 | 0.9874 |
| | memory type | 534.14498 | **0.0001** *** | **0.0003** *** | 23.9032 | **0.0001** *** | **0.0003** *** | 3.40950 | 0.0729 | 0.0972 | 1.4785622 | 0.2239 | 0.2239 | 18.066 | **0.0001** *** | **0.0003** *** | 2.7589 | 0.1023 | 0.1169 | 10.17 | **0.0019** ** | **0.0038** ** | 6.56880 | **0.0131** * | **0.02096** * |
| | x memory | 3.18813 | 0.0763 | 0.6104 | 0.4871 | 0.4846 | 0.7774 | 1.07415 | 0.3046 | 0.7774 | 0.0007181 | 0.9794 | 0.9794 | 1.799 | 0.1845 | 0.738 | 0.4974 | 0.4859 | 0.7774 | 0.2409 | 0.6226 | 0.8172 | 0.13754 | 0.7151 | 0.8172 |
| Difficulty Describing Feelings | main effect | 0.03714 | 0.8456 | 0.9664 | 0.1536 | 0.6950 | 0.9664 | 0.9212 | 0.3484 | 0.929 | 1.6622 | 0.2116 | 0.8464 | 4.3914 | **0.0405** * | 0.324 | 0.12764 | 0.7193 | 0.9664 | 0.05033 | 0.8238 | 0.9664 | 0.0002844 | 0.9845 | 0.9845 |
| | memory type | 517.36453 | **0.0001** *** | **0.0004** *** | 18.4993 | **0.0001** *** | **0.0004** *** | 3.8049 | 0.0605 | 0.0691 | 0.6159 | 0.4308 | 0.4308 | 14.3496 | **0.0003** *** | **0.0008** *** | 5.38190 | **0.0232** * | **0.0309** * | 11.37405 | **0.0012** ** | **0.0024** ** | 6.3540166 | **0.0148** * | **0.02368** * |
| | x memory | 0.01956 | 0.8955 | 0.8955 | 1.0043 | 0.3226 | 0.81 | 1.4142 | 0.2391 | 0.81 | 0.1289 | 0.7223 | 0.8955 | 1.0751 | 0.3038 | 0.81 | 0.02060 | 0.8869 | 0.8955 | 0.69953 | 0.4050 | 0.81 | 0.2071544 | 0.6394 | 0.8955 |
| Externally Oriented Thinking | main effect | 3.626 | 0.0637 | 0.5096 | 0.008462 | 0.9259 | 0.9287 | 0.009136 | 0.9287 | 0.9287 | 2.21124 | 0.1436 | 0.5744 | 1.3035 | 0.2626 | 0.7003 | 0.1867 | 0.6632 | 0.9287 | 0.1516 | 0.6968 | 0.9287 | 0.1699 | 0.6809 | 0.9287 |
| | memory type | 256.011 | **0.0001** *** | **0.0008** *** | 4.384374 | **0.0389** * | 0.0519 | 7.410018 | **0.0081** ** | **0.01456** * | 0.84362 | 0.3683 | 0.3683 | 11.3594 | **0.0014** ** | **0.0056** ** | 1.5750 | 0.2206 | 0.2521 | 8.5439 | **0.0049** ** | **0.0131** * | 7.0438 | **0.0091** ** | **0.01456** * |
| | x memory | 1.787 | 0.1887 | 0.2788 | 1.632662 | 0.2091 | 0.2788 | 4.987981 | **0.0289** * | 0.2312 | 0.04418 | 0.8329 | 0.8938 | 2.5773 | 0.1108 | 0.2788 | 0.0178 | 0.8938 | 0.8938 | 1.6951 | 0.1954 | 0.2788 | 1.8011 | 0.1885 | 0.2788 |
| AQ overall score | main effect | 0.006663 | 0.9304 | 0.9304 | 2.9283 | 0.0960 | 0.256 | 1.30378 | 0.2516 | 0.5032 | 0.2428 | 0.6243 | 0.8324 | 0.009944 | 0.9140 | 0.9304 | 0.3391 | 0.5618 | 0.8324 | 3.385706 | 0.0686 | 0.256 | 3.36673 | 0.0727 | 0.256 |
| | memory type | 123.6 | **0.0001** *** | **0.0008** *** | 9.2063 | **0.0046** ** | **0.0184** * | 1.30230 | 0.2585 | 0.3447 | 1.7499 | 0.1911 | 0.30576 | 1.765288 | 0.1903 | 0.30576 | 0.0134 | 0.9083 | 0.9083 | 1.848122 | 0.1867 | 0.30576 | 0.79797 | 0.3754 | 0.42903 |
| | x memory | 0.1597 | 0.6923 | 0.9499 | 0.2162 | 0.6417 | 0.9499 | 0.53189 | 0.4653 | 0.9499 | 0.5895 | 0.4514 | 0.9499 | 0.003896 | 0.9495 | 0.9499 | 0.9922 | 0.3249 | 0.9499 | 0.003695 | 0.9499 | 0.9499 | 0.02823 | 0.8662 | 0.9499 |
| Social skills | main effect | 1.0093 | 0.3152 | 0.4668 | 0.88357 | 0.3486 | 0.4668 | 0.4567 | 0.4962 | 0.5 | 0.8939 | 0.3501 | 0.4668 | 0.4557 | 0.5 | 0.5 | 3.079827 | 0.0854 | 0.4668 | 0.947 | 0.3396 | 0.4668 | 1.141 | 0.2949 | 0.4668 |
| | memory type | 281.2415 | **0.0001** *** | **0.0008** *** | 15.32501 | **0.0003** *** | **0.0012** ** | 4.5128 | **0.0398** * | 0.05307 | 3.4022 | 0.0665 | 0.076 | 6.5103 | **0.0121** * | **0.01936** * | 0.000372 | 0.9848 | 0.9848 | 13.147 | **0.0006** *** | **0.0016** ** | 8.793 | **0.0040** ** | **0.008** ** |
| | x memory | 0.1717 | 0.6776 | 0.7744 | 0.06995 | 0.7894 | 0.7894 | 2.4293 | 0.1298 | 0.2794 | 1.1372 | 0.2880 | 0.4608 | 0.3433 | 0.5595 | 0.746 | 2.689548 | 0.1026 | 0.2794 | 3.199 | 0.0748 | 0.2794 | 2.187 | 0.1397 | 0.2794 |
| Routines | main effect | 0.3359 | 0.5605 | 0.8153 | 0.05846 | 0.8064 | 0.8153 | 0.6943 | 0.4076 | 0.8153 | 0.06027 | 0.8138 | 0.8153 | 0.4439 | 0.4956 | 0.8153 | 0.05445 | 0.8153 | 0.8153 | 4.0260 | 0.0508 | 0.2316 | 3.693 | 0.0579 | 0.2316 |
| | memory type | 238.1448 | **0.0001** *** | **0.0008** *** | 11.99690 | **0.0011** ** | **0.0044** ** | 1.5204 | 0.2252 | 0.25737 | 2.57170 | 0.1063 | 0.1417 | 5.2850 | **0.0228** * | **0.03648** * | 0.12092 | 0.7292 | 0.7292 | 6.9897 | **0.0110** * | **0.02933** * | 6.394 | **0.0159** * | **0.0318** * |
| | x memory | 0.3796 | 0.5341 | 0.6922286 | 0.02535 | 0.8678 | 0.8678 | 0.4991 | 0.4832 | 0.69223 | 0.80135 | 0.3663 | 0.6922 | 0.2690 | 0.6057 | 0.6922 | 3.32376 | 0.0732 | 0.5856 | 0.9651 | 0.3289 | 0.6922 | 1.390 | 0.2379 | 0.6922 |
| Switching | main effect | 0.57822 | 0.4450 | 0.7178667 | 2.42139 | 0.1257 | 0.6236 | 2.09584 | 0.1559 | 0.6236 | 0.7668 | 0.3795 | 0.7179 | 0.09969 | 0.7462 | 0.7462 | 0.43820 | 0.5074 | 0.7178667 | 0.3757194 | 0.5384 | 0.7179 | 0.1995 | 0.6554 | 0.7462 |
| | memory type | 298.89263 | **0.0001** *** | **0.0004** *** | 17.81333 | **0.0001** *** | **0.0004** *** | 0.25985 | 0.6102 | 0.6444 | 2.9506 | 0.0860 | 0.1376 | 8.76631 | **0.0047** ** | **0.0125** * | 0.20800 | 0.6444 | 0.6444 | 4.1173671 | **0.0496** * | 0.0992 | 1.0770 | 0.3090 | 0.412 |
| | x memory | 0.74336 | 0.3976 | 0.85008 | 0.03754 | 0.8455 | 0.9945 | 0.02353 | 0.8755 | 0.9945 | 0.7370 | 0.4017 | 0.85008 | 0.63509 | 0.4326 | 0.85008 | 1.69891 | 0.1974 | 0.85008 | 0.0000581 | 0.9945 | 0.9945 | 0.4027 | 0.5313 | 0.85008 |
| Imagination | main effect | 1.8922 | 0.1688 | 0.3376 | 3.98698 | 0.0505 | 0.2576 | 1.07725 | 0.2957 | 0.47312 | 0.08745 | 0.7715 | 0.7923 | 0.07460 | 0.7923 | 0.7923 | 0.12303 | 0.7280 | 0.7923 | 2.8703 | 0.0966 | 0.2576 | 2.954 | 0.0937 | 0.2576 |
| | memory type | 231.0527 | **0.0001** *** | **0.0008** *** | 8.81463 | **0.0047** ** | **0.0188** * | 0.12493 | 0.7286 | 0.7286 | 0.23297 | 0.6362 | 0.7286 | 2.24526 | 0.1378 | 0.3675 | 0.17430 | 0.6829 | 0.7286 | 0.6511 | 0.4249 | 0.7286 | 0.453 | 0.5040 | 0.7286 |
| | x memory | 0.3963 | 0.5360 | 0.8575 | 0.08479 | 0.7727 | 0.8575 | 0.03286 | 0.8575 | 0.8575 | 0.05477 | 0.8175 | 0.8575 | 0.07088 | 0.7923 | 0.8575 | 0.97376 | 0.3322 | 0.8575 | 0.7322 | 0.3949 | 0.8575 | 0.461 | 0.4962 | 0.8575 |
| Social behavioural difficulties | main effect | 0.7689 | 0.3904 | 0.5634667 | 2.732627 | 0.0999 | 0.2664 | 1.70765 | 0.1902 | 0.3804 | 0.6501 | 0.4226 | 0.5635 | 0.01248 | 0.9152 | 0.9152 | 0.1912 | 0.6581 | 0.7521 | 3.1164 | 0.0816 | 0.2664 | 3.0396 | 0.0856 | 0.2664 |
| | memory type | 152.7739 | **0.0001** *** | **0.0008** *** | 7.682461 | **0.0073** ** | **0.0292** * | 1.21412 | 0.2772 | 0.3168 | 1.8831 | 0.1820 | 0.2427 | 3.71840 | 0.0550 | 0.1128 | 0.4780 | 0.4811 | 0.4811 | 3.8208 | 0.0564 | 0.1128 | 2.3321 | 0.1317 | 0.21072 |
| | x memory | 0.1080 | 0.7447 | 0.8510857 | 0.006953 | 0.9310 | 0.931 | 0.45021 | 0.5025 | 0.85109 | 0.6280 | 0.4368 | 0.8511 | 0.22923 | 0.6347 | 0.8511 | 3.5435 | 0.0635 | 0.508 | 0.3677 | 0.5458 | 0.8511 | 0.1839 | 0.6687 | 0.85109 |
| Numbers / patterns | main effect | 3.521 | 0.0671 | 0.5368 | 0.6539 | 0.4283 | 0.6836571 | 0.006215 | 0.9384 | 0.9384 | 0.28699 | 0.5982 | 0.6837 | 0.29154 | 0.5948 | 0.6837 | 0.3419 | 0.5685 | 0.6837 | 0.8294 | 0.3649 | 0.6837 | 0.8966 | 0.3479 | 0.68366 |
| | memory type | 364.6 | **0.0001** *** | **0.0004** *** | 32.4788 | **0.0001** *** | **0.0004** *** | 1.407881 | 0.2405 | 0.31771 | 1.60164 | 0.2115 | 0.3177 | 1.46372 | 0.2323 | 0.3177 | 12.5951 | **0.0008** *** | **0.00213** ** | 1.1478 | 0.2780 | 0.3177 | 0.1761 | 0.6741 | 0.6741 |
| | x memory | 3.932 | 0.05 | 0.29712 | 1.2828 | 0.2666 | 0.3554667 | 0.209667 | 0.6494 | 0.74217 | 0.07606 | 0.7867 | 0.7867 | 1.81956 | 0.1857 | 0.29712 | 2.7187 | 0.1062 | 0.29712 | 1.7180 | 0.1838 | 0.29712 | 2.4035 | 0.1203 | 0.29712 |

**TAS:** Toronto Alexithymia Scale; **AQ:** Autism-Spectrum Quotient Short Form Questionnaire for Adults; **FDR:** False-Discovery Rate; **RT:** Reaction Time.

* $p < 0.05$; ** $p < 0.01$; *** $p < 0.001$

**Supplementary Table 2.**

Results of the ANCOVA analysis for the behavioural data from the fMRI guilt recollection task using recollection time as a within-subject variable.

| **Domains** | | **Guilt memories vividness** | | | **Neutral memories vividness** | | |
|---|---|---|---|---|---|---|---|
| | | ***F* stat** | ***p* value** | **FDR** | ***F* stat** | ***p* value** | **FDR** |
| TAS overall score | main effect | 0.72240 | 0.3880 | 0.416 | 0.693661 | 0.4160 | 0.416 |
| | time | 3.75923 | 0.0503 | 0.1006 | 0.001233 | 0.9717 | 0.9717 |
| | x time | 0.02465 | 0.8750 | 0.875 | 1.409992 | 0.2356 | 0.4712 |
| Difficulty Identifying Feelings | main effect | 1.29358 | 0.2587 | 0.5174 | 0.35244 | 0.5558 | 0.5558 |
| | time | 5.18006 | **0.0254 *** | 0.0508 | 0.64067 | 0.4363 | 0.4363 |
| | x time | 0.08543 | 0.7788 | 0.7788 | 0.70093 | 0.4152 | 0.7788 |
| Difficulty Describing Feelings | main effect | 0.02294 | 0.8872 | 0.8872 | 0.311047 | 0.5786 | 0.8872 |
| | time | 13.00668 | **0.0008 ***** | **0.0016 **** | 0.698235 | 0.4029 | 0.4029 |
| | x time | 1.54627 | 0.2190 | 0.438 | 0.484980 | 0.4889 | 0.4889 |
| Externally Oriented Thinking | main effect | 0.2972 | 0.5906 | 0.5906 | 0.94841 | 0.3241 | 0.5906 |
| | time | 0.9366 | 0.3367 | 0.5726 | 0.31780 | 0.5726 | 0.5726 |
| | x time | 0.3286 | 0.5602 | 0.5602 | 2.42693 | 0.1264 | 0.2528 |
| AQ overall score | main effect | 0.01532 | 0.9024 | 0.9024 | 0.03023 | 0.8591 | 0.9024 |
| | time | 7.43517 | **0.0075 **** | **0.015 *** | 0.07589 | 0.7880 | 0.788 |
| | x time | 2.24019 | 0.1380 | 0.276 | 0.24361 | 0.6245 | 0.6245 |
| Social skills | main effect | 0.01514 | 0.9023 | 0.9023 | 0.14399 | 0.7104 | 0.9023 |
| | time | 6.85206 | **0.0129 *** | **0.0258 *** | 0.51696 | 0.4716 | 0.4716 |
| | x time | 0.77820 | 0.3730 | 0.7084 | 0.14006 | 0.7084 | 0.7084 |
| Routines | main effect | 0.11695 | 0.7334 | 0.799 | 0.06091 | 0.7990 | 0.799 |
| | time | 3.15224 | 0.0823 | 0.1646 | 0.12607 | 0.7132 | 0.7132 |
| | x time | 0.03864 | 0.8487 | 0.8487 | 1.89457 | 0.1642 | 0.3284 |
| Switching | main effect | 0.9929 | 0.3226 | 0.5352 | 0.3887 | 0.5352 | 0.5352 |
| | time | 28.0166 | **0.0001 ***** | **0.0002 ***** | 0.1308 | 0.7239 | 0.7239 |
| | x time | 11.0798 | **0.0018 **** | **0.0036 **** | 0.7499 | 0.3870 | 0.387 |
| Imagination | main effect | 0.7180 | 0.4002 | 0.7509 | 0.10856 | 0.7509 | 0.7509 |
| | time | 7.8280 | **0.0084 **** | **0.0168 *** | 1.15471 | 0.2933 | 0.2933 |
| | x time | 1.5644 | 0.2200 | 0.44 | 0.01295 | 0.9068 | 0.9068 |
| Social behavioural difficulties | main effect | 0.008186 | 0.9279 | 0.9279 | 0.04590 | 0.3203 | 0.6406 |
| | time | 9.494478 | **0.0022 **** | **0.0044 **** | 0.01420 | 0.1159 | 0.1159 |
| | x time | 3.209678 | 0.0756 | 0.1512 | 0.47543 | 0.7999 | 0.975 |
| Numbers / patterns | main effect | 0.0164901 | 0.8959 | 0.8959 | 0.984049 | 0.8325 | 0.9279 |
| | time | 4.6670279 | **0.0367 *** | 0.0734 | 2.555762 | 0.9047 | 0.9047 |
| | x time | 0.0008617 | 0.9750 | 0.975 | 0.064720 | 0.4835 | 0.4835 |

**TAS:** Toronto Alexithymia Scale; **AQ:** Autism-Spectrum Quotient Short Form Questionnaire for Adults; **FDR:** False-Discovery Rate.
* $p < 0.05$; ** $p < 0.01$; *** $p < 0.001$

**Supplementary Table 3.**

Results of the linear models testing associations with the memory-related behavioural data from the fMRI guilt recollection task.

| **Memory condition** | **Emotional valence of the neutral memories** | | | **Difference in approach-avoidance motivation** | | | **Difference in salience** | | |
|---|---|---|---|---|---|---|---|---|---|
| | ***t* value** | ***p* value** | **FDR** | ***t* value** | ***p* value** | **FDR** | ***t* value** | ***p* value** | **FDR** |
| TAS overall score | 2.0432 | **0.0486 *** | 0.1458 | 0.6266 | 0.5373 | 0.5373 | -1.4259 | 0.1583 | 0.23745 |
| Difficulty Identifying Feelings | 1.0611 | 0.2985 | 0.4478 | 0.3449 | 0.7401 | 0.7401 | -1.2337 | 0.2215 | 0.4478 |
| Difficulty Describing Feelings | 1.6957 | 0.0940 | 0.282 | 0.2920 | 0.7745 | 0.7745 | -0.8416 | 0.4039 | 0.6059 |
| Externally Oriented Thinking | 2.7062 | **0.0096 **** | **0.0288 *** | 1.10949 | 0.2679 | 0.2679 | -1.38665 | 0.1625 | 0.24375 |
| AQ overall score | 0.7866 | 0.4254 | 0.6381 | 0.9558 | 0.0916 | 0.2748 | 0.6407 | 0.7314 | 0.7314 |
| Social skills | 0.9705 | 0.0605 | 0.17565 | 0.9418 | 0.1171 | 0.17565 | 0.3247 | 0.6396 | 0.6396 |
| Routines | 0.7333 | 0.5257 | 0.5982 | 0.8008 | 0.3979 | 0.5982 | 0.2930 | 0.5982 | 0.5982 |
| Switching | 0.8902 | 0.2095 | 0.31425 | 0.9572 | 0.0841 | 0.2523 | 0.2910 | 0.5813 | 0.5813 |
| Imagination | 0.5792 | 0.8349 | 0.8349 | 0.7202 | 0.5328 | 0.8349 | 0.7145 | 0.5648 | 0.8349 |
| Social behavioural difficulties | 0.9154 | 0.1722 | 0.2583 | 0.9489 | 0.1059 | 0.2583 | 0.5990 | 0.7903 | 0.7903 |
| Numbers / patterns | 0.1642 | 0.3221 | 0.3983 | 0.7973 | 0.3983 | 0.3983 | 0.0600 | 0.1194 | 0.3582 |

**TAS:** Toronto Alexithymia Scale; **AQ:** Autism-Spectrum Quotient Short Form Questionnaire for Adults; **FDR:** False-Discovery Rate.
* $p < 0.05$; ** $p < 0.01$

**Supplementary Table 4.**

Results of the linear models testing associations with the mental arithmetics-related behavioural data from the fMRI guilt recollection task.

| **Distractor condition** | **Accuracy** | | **Mean RT** | | **Mean correct RT** | |
|---|---|---|---|---|---|---|
| | ***t* value** | ***p* value** | ***t* value** | ***p* value** | ***t* value** | ***p* value** |
| TAS overall score | 0.5788 | 0.5583 | 0.7283 | 0.4681 | 0.8398 | 0.4032 |
| Difficulty Identifying Feelings | 0.1327 | 0.8993 | 1.3166 | 0.1979 | 1.3169 | 0.1842 |
| Difficulty Describing Feelings | 0.5981 | 0.5543 | 0.1150 | 0.9130 | 0.22388 | 0.8188 |
| Externally Oriented Thinking | 0.9200 | 0.3618 | -0.1710 | 0.8602 | 0.05825 | 0.9538 |
| AQ overall score | 0.7736 | 0.4288 | -1.1043 | 0.2731 | -1.19130 | 0.2341 |
| Social skills | 0.3557 | 0.7212 | -0.2903 | 0.7682 | -0.37035 | 0.7151 |
| Routines | -0.05195 | 0.9564 | -1.3728 | 0.1733 | -1.502122 | 0.1374 |
| Switching | 1.26713 | 0.2120 | 0.7769 | 0.4282 | 0.80993 | 0.4157 |
| Imagination | -0.5426 | 0.5961 | -1.1284 | 0.2632 | -1.2791 | 0.2046 |
| Social behavioural difficulties | 0.2640 | 0.7858 | -0.7109 | 0.4873 | -0.82646 | 0.4132 |
| Numbers / patterns | 1.5336 | 0.1285 | -1.3778 | 0.1702 | -1.3417 | 0.1833 |

**TAS:** Toronto Alexithymia Scale; **AQ:** Autism-Spectrum Quotient Short Form Questionnaire for Adults; **RT:** Reaction Time.

#### Supplementary Table 5.

Associations of alexithymia domains with the neuroimaging patterns related to autistic traits derived from the whole-brain analyses.

| **Findings** | **Difficulty Identifying Feelings** | | | **Difficulty Describing Feelings** | | | **Externally Oriented Thinking** | | | **TAS overall score** | | |
|---|---|---|---|---|---|---|---|---|---|---|---|---|
| | ***t* score** | ***p* value** | **FDR** | ***t* score** | ***p* value** | **FDR** | ***t* score** | ***p* value** | **FDR** | ***t* score** | ***p* value** | **FDR** |
| **Task-dependent functional connectivity (PPI)** | | | | | | | | | | | | |
| R sATL [a] - R SFG | -2.088 | **0.0405 *** | **0.0405 *** | -4.084 | **0.0001 ***** | **0.0005 ***** | -2.276 | **0.026 *** | **0.0347 *** | -3.474 | **0.0009 ***** | **0.0018 **** |
| VTA - B PCC | -3.654 | **0.0005 ***** | **0.000998 ***** | -3.528 | **0.0008 ***** | **0.0010 ***** | -2.415 | **0.0184 *** | **0.0184 *** | -4.292 | **0.0001 ***** | **0.0002 ***** |
| VTA - R Hipp | -1.126 | 0.264 | 0.4067 | -1.137 | 0.260 | 0.4067 | 0.141 | 0.888 | 0.888 | -1.032 | 0.305 | 0.4067 |
| L rSTG [b] - L PoCG | -1.048 | 0.298 | 0.4093 | -1.427 | 0.158 | 0.4093 | 0.388 | 0.699 | 0.699 | -1.029 | 0.307 | 0.4093 |
| **Task-evoked activity** | | | | | | | | | | | | |
| R PoCG | -1.540 | 0.128 | 0.2027 | -1.447 | 0.152 | 0.2027 | -0.693 | 0.490 | 0.490 | -1.636 | 0.106 | 0.2027 |

**TAS:** Toronto Alexithymia Scale; **FDR:** False-Discovery Rate; **R:** right; **B:** bilateral; **L:** left; **sATL:** superior Anterior Temporal Lobe; **SFG:** superior Frontal Gyrus; **VTA:** Ventral Tegmental Area; **PCC:** Posterior Cingulate Cortex; **Hipp:** Hippocampus; **rSTG:** rostral Superior Temporal Gyrus; **PoCG:** Postcentral Gyrus.

* $p < 0.05$; ** $p < 0.01$; *** $p < 0.001$

[a] MNI (57, -3, -6) as described by Zareba et al. (2024).

[b] This ROI pertains to the STG0 subdivision as described in the work by Hoffman and Lambon-Ralph (2018).

#### Supplementary Table 6.

Associations of autistic traits with alexithymia domains and related neuroimaging patterns derived from the whole-brain analyses.

| **Findings and domains** | **Social Skills** | | | **Routines** | | | **Switching** | | | **Imagination** | | | **Numbers / patterns** | | | **Social Behavioural Difficulties** | | | **AQ overall score** | | |
|---|---|---|---|---|---|---|---|---|---|---|---|---|---|---|---|---|---|---|---|---|---|
| | ***t* score** | ***p* value** | **FDR** | ***t* score** | ***p* value** | **FDR** | ***t* score** | ***p* value** | **FDR** | ***t* score** | ***p* value** | **FDR** | ***t* score** | ***p* value** | **FDR** | ***t* score** | ***p* value** | **FDR** | ***t* score** | ***p* value** | **FDR** |
| **Task-dependent functional connectivity (PPI)** | | | | | | | | | | | | | | | | | | | | | |
| R rSTG [a] - L Pcun | -3.406 | **0.0011 **** | **0.0039 **** | -0.281 | 0.780 | 0.78 | -3.812 | **0.0003 ***** | **0.0021 **** | -0.305 | 0.761 | 0.78 | -1.460 | 0.149 | 0.2086 | -2.532 | **0.0136 *** | **0.0238 *** | -2.715 | **0.00837 **** | **0.0195 *** |
| **Alexithymia domains** | | | | | | | | | | | | | | | | | | | | | |
| Difficulty Identifying Feelings | 2.973 | **0.00406 **** | **0.007 **** | 0.913 | 0.36453 | 0.36 | 4.415 | **0.0000365 ***** | **0.0003 ***** | 1.554 | 0.12466 | 0.145 | 2.631 | **0.0105 *** | **0.0147 *** | 3.267 | **0.0017 **** | **0.00397 **** | 3.841 | **0.000269 ***** | **0.0009 ***** |
| Difficulty Describing Feelings | 4.424 | **0.00004 ***** | **0.00006 ***** | 1.647 | 0.10408 | 0.121 | 5.298 | **0.00000133 ***** | **0.000006 ***** | 3.351 | **0.00131 **** | **0.0018 **** | 1.275 | 0.206451 | 0.206 | 5.253 | **0.000002 ***** | **0.000006 ***** | 4.941 | **0.000005 ***** | **0.000012 ***** |
| Externally Oriented Thinking | 2.672 | **0.00939 **** | 0.056 | 1.103 | 0.27407 | 0.27 | 1.933 | 0.0574 | 0.13 | 1.397 | 0.1669 | 0.23 | -1.134 | 0.26078 | 0.27 | 2.470 | **0.01599 *** | 0.056 | 1.666 | 0.100250 | 0.18 |
| TAS overall score | 4.319 | **0.00005 ***** | **0.00009 ***** | 1.480 | 0.1433 | 0.1433 | 5.313 | **0.00000125 ***** | **0.000009 ***** | 2.590 | **0.011700 *** | **0.016 *** | 1.600 | 0.1143 | 0.13 | 4.754 | **0.0000105 ***** | **0.00003 ***** | 4.695 | **0.0000131 ***** | **0.00003 ***** |

**TAS:** Toronto Alexithymia Scale; **AQ:** Autism-Spectrum Quotient Short Form Questionnaire for Adults; **FDR:** False-Discovery Rate; **R:** right; **L:** left; **rSTG:** rostral Superior Temporal Gyrus; **Pcun:** Precuneus.

* $p < 0.05$; ** $p < 0.01$; *** $p < 0.001$

[a] This ROI pertains to the STG0 subdivision as described in the work by Hoffman and Lambon-Ralph (2018).

### Supplementary Table 7.

Mediation analysis results on the relevant neuroimaging findings.

| Neuroimaging findings | Mediator | Total effect | | Direct effect | | Mediation effect | |
|---|---|---|---|---|---|---|---|
| | | ***p* value** | **Confidence Interval (95%)** | ***p* value** | **Confidence Interval (95%)** | ***p* value** | **Confidence Interval (95%)** |
| **Autism as mediator** | | | | | | | |
| R rSTG [a] - L Pcun (PPI) | Social Skills | **<2e-16 ***** | -0.0880454 ; -0.0483257 | **<2e-16 ***** | -0.0832042 ; -0.0417759 | 0.1374 | -0.0154739 ; 0.0019202 |
| | Switching | **<2e-16 ***** | -0.0886055 ; -0.0484137 | **<2e-16 ***** | -0.0853666 ; -0.0391454 | 0.2172 | -0.0190701 ; 0.0045716 |
| | Social Behavioural Difficulties | **<2e-16 ***** | -0.0881795 ; -0.0484968 | **<2e-16 ***** | -0.0898618 ; -0.0443032 | 0.7998 | -0.0105780 ; 0.0092494 |
| | AQ overall score | **<2e-16 ***** | -0.0887169 ; -0.0481912 | **<2e-16 ***** | -0.0909524 ; -0.0429690 | 0.91 | -0.0137278 ; 0.0103919 |
| **Alexithymia as mediator** | | | | | | | |
| R sATL [b] - R SFG (PPI) | Difficulty Identifying Feelings | **<2e-16 ***** | -0.1771136 ; -0.0930014 | **<2e-16 ***** | -0.1739932 ; -0.0808264 | 0.4484 | -0.0272252 ; 0.0103629 |
| | Difficulty Describing Feelings | **<2e-16 ***** | -0.1762321 ; -0.0935797 | **<2e-16 ***** | -0.1496171 ; -0.0645459 | **0.0228 *** | -0.0567703 ; -0.003826 |
| | TAS overall score | **<2e-16 ***** | -0.1778260 ; -0.0933880 | **<2e-16 ***** | -0.1613444 ; -0.0694340 | 0.0972 | -0.0461804 ; 0.0040369 |
| VTA - B PCC (PPI) | Difficulty Identifying Feelings | **<2e-16 ***** | -0.1666815 ; -0.0867135 | **<2e-16 ***** | -0.1476648 ; -0.0758210 | 0.0568 | -0.0375523 ; 0.0003889 |
| | Difficulty Describing Feelings | **<2e-16 ***** | -0.1673426 ; -0.0872103 | **<2e-16 ***** | -0.1551516 ; -0.0742074 | 0.1942 | -0.0341088 ; 0.0068337 |
| | TAS overall score | **<2e-16 ***** | -0.1675803 ; -0.0858625 | **<2e-16 ***** | -0.1426236 ; -0.0706136 | **0.0458 *** | -0.0442953 ; -0.0002182 |

**TAS:** Toronto Alexithymia Scale; **AQ:** Autism-Spectrum Quotient Short Form Questionnaire for Adults; **PPI:** task-dependent functional connectivity; **R:** right; **L:** left; **B:** bilateral; **rSTG:** rostral Superior Temporal Gyrus; **Pcun:** Precuneus; **sATL:** superior Anterior Temporal Lobe; **SFG:** Superior Frontal Gyrus; **VTA:** Ventral Tegmental Area; **PCC:** Posterior Cingulate Cortex; **Total effect:** direct effect between two variables, controlling for the mediator.

* $p < 0.05$; *** $p < 0.001$

[a] This ROI pertains to the STG0 subdivision as described in the work by Hoffman and Lambon-Ralph (2018).

[b] MNI (57, -3, -6) as described by Zareba et al. (2024).
